# Single-Dose AAV Gene Therapy With a Dual-Targeting BCMA/GPRC5D T-Cell Engager Outperforms Monospecific Engagers in Multiple Myeloma Mouse Xenografts

**DOI:** 10.64898/2026.12.06.771721

**Authors:** Pin-Yi Wang, Chun-Yu Chen, Brian Hutzen, Xiaokui Mo, Andrea M. Glaspell, Mark A. Currier, Allen Reha, Samit Varma, Brian Kaspar, Timothy P. Cripe

## Abstract

Multiple myeloma (MM) remains incurable despite active treatments including chemotherapy, stem cell transplant, CAR-T cells, and bispecific antibodies. We sought to improve tumor control using recombinant adeno-associated virus (rAAV)-based T-cell engager (TCE) gene therapy to provide a long-lasting, single dose, off-the-shelf treatment and compared single and dual-targeted constructs. *In vitro*, BCMA- and GPRC5D-targeting TCEs mediated specific T-cell killing of target cells expressing the cognate antigen, while dual-targeting (BCMA/GPRC5D) TCEs eliminated target cells expressing either antigen (“or” logic gate). *In vivo*, mice treated with rAAVs encoding single-targeting TCEs or a mixture of both rAAVs initially showed reduced tumor burden but the effect was not durable. In contrast, mice treated with the BCMA/GPRC5D dual-targeting rAAV remained tumor-free until the end of the study, likely due to ∼2-fold tighter binding to target cells than either single target TCE. The minimum effective rAAV dose was 3×10¹¹ and 1×10¹² vg/kg for male and female mice, respectively, which yielded steady state serum levels of 1-10 ng/mL. We demonstrate that tumor-targeted TCEs for multiple myeloma can be delivered via rAAV to achieve durable expression *in vivo*. Furthermore, our results suggest that dual-targeting trispecific TCEs against BCMA and GPRC5D are more effective than either single-targeting therapies alone.

## Introduction

Multiple myeloma (MM) is the second most common hematologic malignancy, accounting for approximately 10% of hematologic malignancies and 1% to 2% of all cancers worldwide (1). The current standard of care for newly diagnosed multiple myeloma (NDMM) primarily relies on multi-drug induction regimens combining proteasome inhibitors (e.g., bortezomib), immunomodulatory drugs (IMiDs, e.g., lenalidomide), corticosteroids (dexamethasone), and anti-CD38 monoclonal antibodies (e.g., daratumumab), followed by autologous stem cell transplantation if eligible (2). For relapsed/refractory multiple myeloma (RRMM), treatment options increasingly include T-cell-redirected therapies—such as chimeric antigen receptor T-cell (CAR-T, e.g., idecabtagene vicleucel) therapy (3) or bispecific antibodies (e.g., teclistamab (4) and talquetamab (5)) to target cell-surface markers like B-cell maturation antigen (BCMA; TNFRSF17) and G-protein-coupled receptor family C group 5 member D (GPRC5D). The widespread adoption of multi-agent frontline regimens and novel immunotherapies has substantially improved clinical outcomes, with unprecedented rates of minimal residual disease negativity. Consequently, the 5-year relative survival rate has increased from approximately 32% in the mid-1990s to 62.4% today (6). Despite achieving deep responses with modern regimens, MM remains an incurable disease as most patients eventually relapse. The emergence of resistance to multiple therapeutic classes through clonal evolution (7, 8), together with antigen loss or downregulation and T-cell dysfunction following single-antigen–directed CAR-T-cell or bispecific T-cell engager therapy (9–12), highlights the critical unmet need for strategies capable of overcoming tumor heterogeneity and therapeutic resistance.

BCMA/TNFRSF17 is a cell-surface protein primarily expressed on mature plasma cells (13), and serves as a leading therapeutic target for the treatment of multiple myeloma. GPRC5D is an orphan G-protein-coupled receptor also highly expressed on myeloma cells that has emerged as a potential therapeutic target to address BCMA-low or BCMA-negative disease while potentially reducing systemic off-target toxicity (14). Targeting both molecules via a dual-specific CAR-T cell (15) or a tri-specific T cell engager (16) has shown encouraging early clinical results.

Conventional recombinant protein therapies generally require repeated systemic administration and may be limited by serum clearance and peak-to-trough pharmacokinetic fluctuations, while autologous cell therapies require complex, individualized manufacturing and quality-control processes. To overcome these obstacles, we previously established a novel platform utilizing recombinant adeno-associated virus (rAAV) vectors to achieve off-the-shelf, sustained in vivo production of T-cell-engaging biotherapeutics from a single dose (17, 18). Here, we applied the platform to multiple myeloma and demonstrated that we could produce functional TCEs targeting MM-associated antigens BCMA, GPRC5D, or both using an AAV-expression system *in vitro* and *in vivo*.

## Materials & Methods

(Additional experimental details are provided in the Supplementary Methods.)

### Cell Lines

Human multiple myeloma (MM) cell lines (MM.1S, NCI-H929, RPMI-8226), HEK293T, and A673 were obtained from ATCC (Manassas, VA, USA), and Jurkat NFAT-Luc cells from BPS Bioscience (San Diego, CA, USA; Cat #60621). Luciferase-GFP MM, A673-BCMA, and A673-GPRC5D lines were generated via lentiviral transduction expressing CMV-driven Firefly Luciferase-eGFP (BPS Bioscience; Cat #79692-P), BCMA (G&P Biosciences, Santa Clara, CA, USA; Cat #LTV-BCMA), or GPRC5D (G&P Biosciences; Cat #LTV-GPRC5D) per manufacturers’ protocols. Cell lines were authenticated by STR profiling and mycoplasma-tested by IDEXX Bioanalytics (Columbia, MO, USA). Human peripheral blood mononuclear cells (PBMCs) from healthy donors were purchased from CGT Global (Folsom, CA, USA; Cat #PBMC100C).

### AAV viral vector construction and production

DNA sequences for the TCEs in this study were assembled using SnapGene software 8.2.2 (GSL Biotech LLC, San Diego, CA, USA) and codon-optimized. Recombinant AAV vectors were packaged into AAVrh74 capsids and titrated by VectorBuilder Inc. (Chicago, IL, USA).

### Animals

NSG-SGM3 (#013062), BALB/cJ (# 000651), and C57BL/6J (#000664) mice were purchased from The Jackson Laboratory (Bar Harbor, ME, USA). All animal experiments followed institutional guidlines and were approved by the Institutional Animal Care and Use Committee of the Abigail Wexner Research Institute (protocol #AR18–00084).

### Efficacy Studies

NSG-SGM3 mice were intravenously (i.v) implanted with 1x10^6^ MM.1S-LucGFP cells. Except for Figure 6, AAVrh74 treatments were administered blinded. To account for sex-dependent differences in transgene expression (19), females received a 3-fold higher AAV dose than males. Human PBMCs (Lot #2408050027) were administered i.v. in two doses of 5 x 10^6^cells, one week apart. Mice were monitored weekly for clinical condition, body weight, and tumor progression. Humane endpoints were defined as greater than 20% weight loss or average tumor radiance ≥ 1 x 10^10^ p/s/cm^2^/sr.

### Statistical analysis

Statistical analyses were performed using SAS 9.4 (SAS Institute, Cary, NC) and GraphPad Prism 10.6.0 (GraphPad Software). Longitudinal tumor growth was analyzed using linear mixed-effects models, with gourp diffrences assessed by comparing the estimaited slopes using least-squares (LS) means. Cumulative incidence of tumor-related death was compared using Gray’s test. P-values were adjusted for multiple comparisions using the Hochberg method.

### LLM usage

AI tools were used for language editing, grammar correction, text polishing and literature searches. All AI-assisted content was independently reviewed and verified by authors, who take full responsibility for final manuscript.

## Results

### T-cell engagers expressed via AAV-based vectors effectively mediate target-specific killing of multiple myeloma antigen-expressing cells

To develop AAV-based expression of T-cell engagers (TCEs), we designed four AAV constructs encoding sequences of bispecific TCEs consisting of two tandem single-chain variable fragments (scFvs), with the N-terminal end targeting BCMA and the C-terminal end recognizing the T-cell marker CD3ε (hereafter referred to as BCMA bispecific TCE (BsTCE)). Similarly, we generated one viral construct expressing a TCE against GPRC5D (GPRC5D BsTCE) and two constructs expressing trispecific TCEs targeting both BCMA and GPRC5D, designated as BCMA/GPRC5D TriTEs. The AAV vector framework design is based on our previous studies (17, 18). Within the two inverted terminal repeats (ITRs), expression of all TCEs is driven by a ubiquitous, highly potent, synthetic hybrid cytomegalovirus early enhancer/chicken β-actin (CAG) promoter. We incorporated the Secrecon signal peptide (sec) (20) to facilitate protein secretion, followed by oPRE (omitted from the BCMA/GPRC5D TriTE constructions due to AAV packaging capacity limitation), a truncated version of the woodchuck hepatitis virus posttranscriptional regulatory element (WPRE), which stabilizes and enhances transgene expression (21), and a polyadenylation site (pA) (**Figure 1A**).

**Figure 1.**
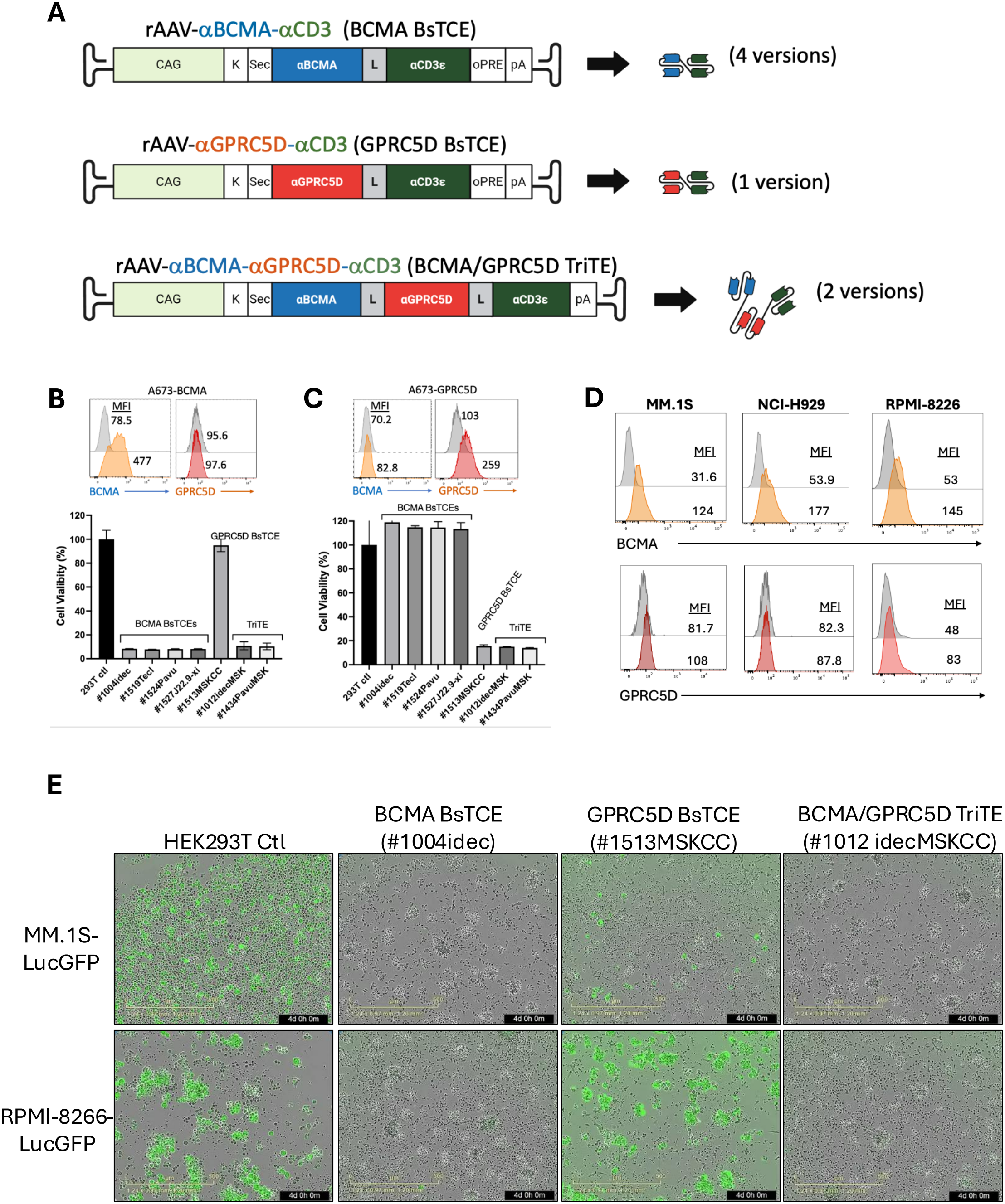
AAV plasmids expressing BCMA, GPRC5D, and BCMA/GPRC5D-targeting TCEs mediate target-specific killing. **A.** Schematics of AAV plasmids encoding anti-BCMA × anti-CD3 (BCMA BsTCE), anti-GPRC5D × anti-CD3 (GPRC5D BsTCE), and anti-BCMA × anti-GPRC5D × anti-CD3 (BCMA/GPRC5D TriTE). CAG, cytomegalovirus (CMV) early enhancer/chicken β-actin promoter; K, Kozak sequence; Sec, secretion signal peptide; oPRE, a truncated version of the woodchuck hepatitis virus posttranscriptional regulatory element (WPRE); pA, polyadenylation site. TCE proteins consist of single-chain variable fragments (scFvs) targeting BCMA (various clones), GPRC5D (MSKCC#109), and CD3 (clone L2K-07), joined by a peptide linker (L). **B and C.** Top: Expression of BCMA and GPRC5D on A673 cells expressing the respective MM-associated markers, assessed by flow cytometry. Bottom: *In vitro* T-cell killing via BCMA- or GPRC5D-targeting BsTCEs or BCMA/GPRC5D TriTEs. A673-BCMA (**B**) and A673-GPRC5D (**C**) target cells were treated with HEK293T supernatants containing different TCE clones and co-cultured with huPBMCs (effectors) at an E/T ratio of 10. Seven days after co-culture, an MTS assay was performed following removal of floating effector cells and dead cells to exclude non-adherent cells. Data are representative of multiple independent experiments showing similar trends. N = 3; error bars represent SD. **D.** Evaluation of BCMA and GPRC5D surface expression on MM cell lines by flow cytometry. **E.** IncuCyte imaging of *in vitro* T-cell killing assays using MM.1S-LucGFP (top row) and RPMI8226-LucGFP (bottom row) cells. MM cell lines were co-cultured with huPBMCs (effectors) and HEK293T supernatants containing lead MM TCEs at an E/T ratio of 10:1. Images were acquired after 4 days of co-culture. For **B**-**D**, MFI, mean fluorescence intensity; gray shading, unstained control; colored shading, surface antigen staining.

To validate the constructs, we generated A673 Ewing sarcoma cells stably expressing BCMA or GPRC5D as tumor targets. Use of these cells ensured that each TCE-mediated T cell killing of tumor cells was target-specific. In addition, their adherent growth enable microscopic assessment of tumor cell killing and separation of tumor and effector cells for viability anlaysis. We used healthy-donor human peripheral blood mononuclear cells (huPBMCs) as the T-cell effectors and conditioned media from AAV plasmid-transfected HEK293T cells as the source of MM-targeting TCEs. When co-cultured with huPBMCs at an E:T ratio of 10, A673-BCMA cell viability decreased to approximately 30% by day 3 in the presence of conditioned media containing any of the four BCMA BsTCEs or the two BCMA/GPRC5D TriTEs, but not the GPRC5D BsTCE (**Supplementary Figure 1**). Viability further declined to approximately 10% by day 7 compared with the HEK293T control conditioned media (**Figure 1B**). Conversely, A673-GPRC5D cell viability decreased only in the presence of GPRC5D BsTCE or the BCMA/GPRC5D TriTEs (**Figure 1C**). These results demonstrate target-specific cytotoxicity mediated by TCEs in the conditioned media, confirming functionality of all AAV vectors targeting BCMA and GPRC5D.

We next evaluated the surface expression profiles of BCMA and GPRC5D in the human MM cell lines MM.1S, NCI-H929, and RPMI-8226 by flow cytometry. While all three cell lines expressed substantial levels of BCMA, low-to-moderate GPRC5D expression was detected only on MM.1S cells and was virtually undetectable on the other two cell lines (**Figure 1D**). Although we were unable to quantify cytotoxicity of these suspension MM cell lines using our standard assay, we tracked real-time, TCE-mediated T-cell killing of MM.1S, and RPMI-8226 luciferase/GFP reporter cell lines (MM.1S-LucGFP, RPMI-8226-LucGFP) using the IncuCyte imaging system. MM.1S cells (BCMA^+^/GPRC5D^+^) were sensitive to all selected MM-targeting TCEs, BCMA BsTCE (#1004idec), GPRC5D BsTCE (#1513MSKCC), and BCMA/GPRC5D TriTE (#1012idecMSKCC), whereas RPMI-8226 cells (BCMA^+^/GPRC5D^-^) responded only to BCMA BsTCE- or BCMA/GPRC5D TriTE-mediated T-cell killing (**Figure 1E**). Similar results were observed using conditioned media from HEK293T cells transduced with AAVrh74 packaging the same constructs to treat A673-BCMA, A673-GPRC5D, and MM.1SLucGFP cells (data not shown). These findings demonstrate that our AAV vectors produce functional MM-targeting TCEs capable of mediating T-cell killing in cells expressing either exogenous or endogenous target antigens.

### BCMA/GPRC5D TriTE exhibits superior binding to MM.1S cells compared with BCMA or GPRC5D BsTCEs

Based on the results of in vitro killing assays, we selected lead constructs for each, including BCMA BsTCE (#1004idec), which contains an anti-BCMA scFv derived from idecabtagene vicleucel (an FDA-approved BCMA CAR-T) and was selected for its consistent activity across the BCMA-expressing tumor cell lines tested, and GPRC5D BsTCE (#1513MSKCC) contains an scFv from the investigational CAR-T MCARH109 (14). The BCMA/GPRC5D TriTE (#1012idecMSKCC) incorporates the two tumor-targeting scFvs described above.

We first verified the functionality of the His-tagged, purified MM-targeting TCEs by treating A673-BCMA or A673-GPRC5D cells with varying concentrations of TCEs in an in vitro T-cell killing assay. After 3 days of incubation with A673-BCMA cells, the BCMA BsTCE and the BCMA/GPRC5D TriTE mediated similarly potent T-cell killing across concentrations ranging from 78.1 pM to 1250 pM, whereas the GPRC5D BsTCE had no effect (**Figure 2A**). Although the A673-GPRC5D cell viability profile was similar between the GPRC5D BsTCE and BCMA/GPRC5D TriTE treatment groups (**Figure 2B**), the cytotoxicity mediated by the BCMA/GPRC5D TriTE was less potent against A673-GPRC5D than A673-BCMA cells at identical concentrations, suggesting differences in the binding affinities of the tumor-targeting arms.

**Figure 2.**
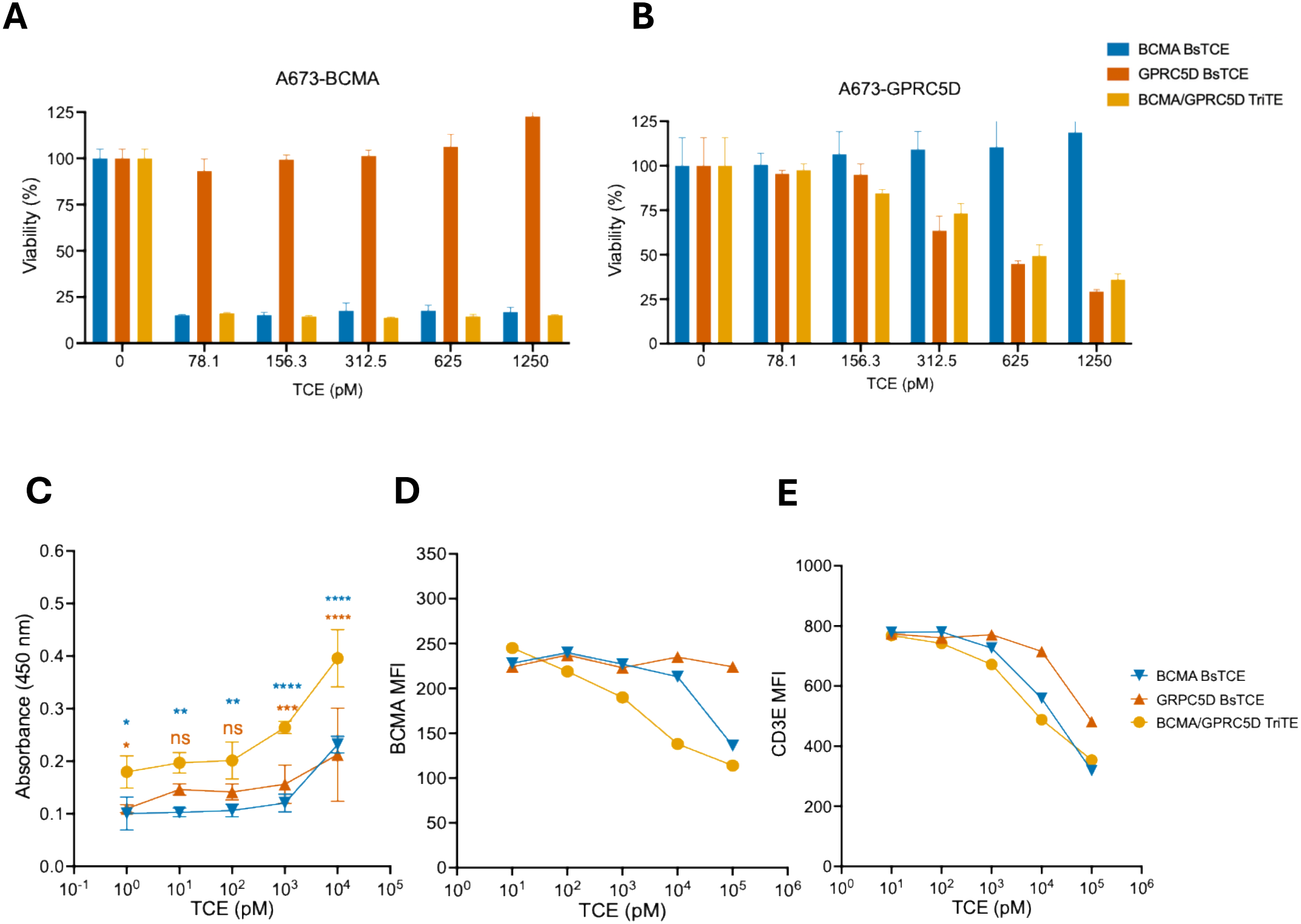
BCMA/GPRC5D TriTE exhibits superior binding to MM.1S cells compared with BCMA or GPRC5D BsTCE. **A and B.** MTS assay for *in vitro* T-cell killing via BCMA-, GPRC5D- or BCMA/GPRC5D-targeting TCEs. A673-BCMA (**A**) and A673-GPRC5D (**B**) cells were treated with various concentrations of purified lead BCMA- or GPRC5D-BsTCEs or BCMA/GPRC5D TriTE proteins and co-cultured with huPBMCs at an E/T ratio of 10 for 3 days. N=3, error bars represent SD. **C–E.** Evaluation of MM TCE binding to both tumor-cell and T-cell targets. Various concentrations of purified His-tagged MM TCEs were incubated with MM.1S or Jurkat cells for 2 hours. **C.** Binding of MM TCEs to MM.1S cells was detected using an HRP-conjugated anti-His antibody, followed by tetramethylbenzidine (TMB) colorimetric development and absorbance measurement at 450 nm. **D and E.** Competition assays were performed by staining MM.1S cells with an anti-BCMA antibody **(D)** or Jurkat cells with an anti-CD3ε antibody **(E)**, followed by flow cytometry analysis to assess competition between MM TCEs and the respective antibodies for cell-surface binding. For panel **C,** a two-way ANOVA followed by Tukey’s multiple-comparisons test was used to determine statistically significant differences between TCEs at each concentration. Color-coded asterisks indicate statistical significance for comparisons between BCMA/GPRC5D TriTE and either BCMA BsTCE (blue asterisks/ns) or GPRC5D BsTCE (red-orange asterisks/ns). N=3, error bars represent SD. *, *p* < 0.05; **, *p* < 0.01; ***, *p* < 0.001; ****, *p* < 0.0001. Panels **D** and **E** show representative results. MFI, mean fluorescence intensity.

To evaluate the relative tumor antigen engagement of the MM-targeting TCEs, we incubated MM.1S cells with various concentrations of purified TCE proteins and used the His-tag to detect binding with an HRP-conjugated anti-His antibody, measuring absorbance at OD450 nm. The BCMA/GPRC5D TriTE protein demonstrated significantly stronger dose-dependent target-binding than either single BsTCE across nearly all concentrations, with approximately 1.77-2.2-fold higher binding than BCMA BsTCE and 1.3-1.9-fold higher than GPRC5D BsTCE (**Figure 2C**). Because the C-terminal His-tag interfered with direct assessment of the CD3ε binding (not shown), we used an indirect flow cytometry-based competition assay to evlaute TCE binding to their respective targets. The BCMA/GPRC5D TriTE competed with an anti-BCMA antibody for staining on MM.1S cells at much lower concentrations than the BCMA BsTCE (**Figure 2D**). In contrast, the two constructs showed similar concentration-dependent competition for CD3ε antibody staining on Jurkat (T) cells (**Figure 2E**). As expected, the GPRC5D BsTCE showed no competition for BCMA staining on MM.1S cells but required higher concentrations to compete with the anti-CD3ε antibody on Jurkat cells than the other two TCEs. As an experimental control, none of the three TCEs showed competitive binding against the unrelated pan-leukocyte marker CD45 on Jurkat cells (**Supplementary Figure 2**). These results suggest that the BCMA/GPRC5D TriTE engages target tumor cells more efficiently than either the BCMA or GPRC5D single BsTCEs while maintaining comparable CD3 binding, highlighting a cooperative avidity effect that may enhance T-cell-mediated antitumor activity.

### Dual tumor-antigen targeting improves the durability of AAV-delivered MM-targeting TCE efficacy in a multiple myeloma xenograft model

To evaluate the *in vivo* efficacy of AAV-expressed TCE therapy against MM, we packaged the lead TCE constructs described above into the AAVrh74 serotype and tested them in a metastatic MM.1S xenograft model. The model was established by tail-vein injection of a luciferase/GFP dual-reporter version of MM.1S (MM.1S-LucGFP) into NOD.Cg-*Prkdc^scid^ Il2rg^tm1Wjl^* Tg(CMV-IL3,CSF2,KITLG)1Eav/MloySzJ (NSG-SGM3) mice on day 0. AAV vectors were administed systemically on day 4, followed by two doses of 5 × 10 huPBMCs (as the T-cell source) on day 5 and one week later. Weekly bioluminescence imaging was perfomed to monitor disease progression (**Figure 3A**). Without TCE or huPBMC treatment, mice receiving 1 × 10 MM.1S-LucGFP cells quickly succumbed to tumor burden (radiance > 1 × 10¹ p/s/cm^2^/sr) by weeks 5– 6, accompanied by a sharp decline in body weight (**Figures 3B and 3C, black lines**). Meanwhile, mice receiving huPBMCs alone (eGFP control group) showed significantly delayed tumor engraftment and lower overall tumor burden than the saline-only control group, indicating an allogeneic effect of huPBMCs against the implanted tumor cells, a phenomenon frequently observed in our previous studies (17, 18). Addition of AAV encoding either the BCMA or GPRC5D BsTCE further delayed tumor engraftment and reduced tumor burden compared with the eGFP control group. However, most animals in these single-antigen BsTCE groups eventually succumbed to disease progression.

**Figure 3.**
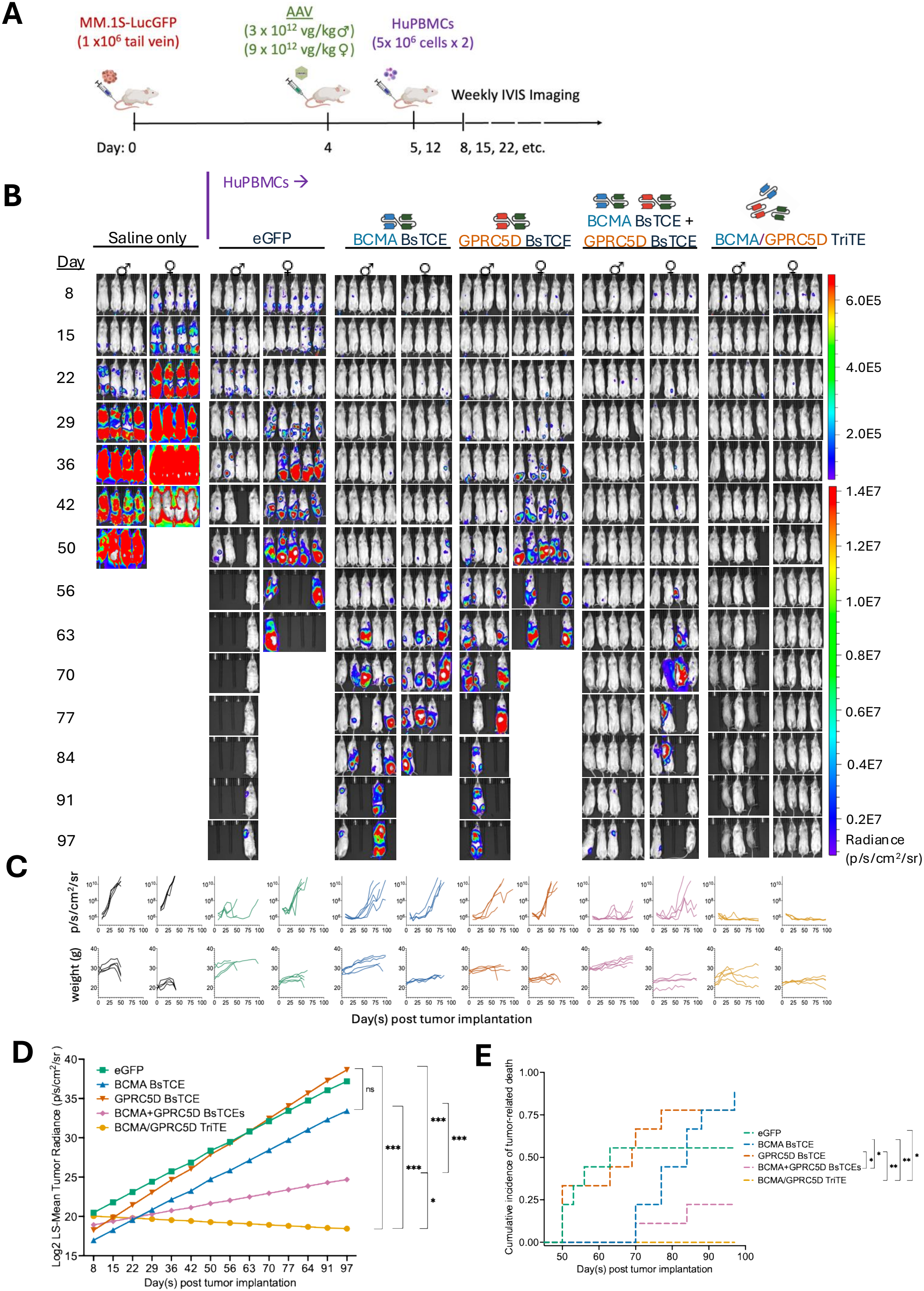
Dual tumor-antigen targeting improves the durability of AAV-delivered MM-targeting TCE efficacy in a multiple myeloma xenograft model. **A.** Treatment regimen and timeline for the in vivo evaluation of MM AAV-TCE efficacy. Immunodeficient NSG-SGM3 mice were implanted via tail-vein injection with 1 x 10^6^ MM.1S-LucGFP cells. On day 4 post-implantation, mice received a blinded intravenous injection of either AAVrh74 MM-targeting TCEs or a control eGFP virus (*n* = 9 per group). Female mice received a 3-fold higher AAV dose than males to counteract known sex-dependent reductions in transgene expression. The BCMA + GPRC5D combination group received the fixed single dose of each vector, totaling a 2× AAV load. Two doses of 5 x 10^6^ human PBMCs were administered intravenously at day 5 and one week later. Saline-only control mice received neither AAV nor huPBMCs (*n* = 4 per sex). **B.** Longitudinal bioluminescent imaging of mice from each treatment group over time. **C.** Individual whole-body bioluminescent signals (tumor radiance in p/s/cm^2^/sr) and body weights (g) over time for each respective treatment group. **D.** Longitudinal tumor progression represented as Least Squares (LS) mean tumor radiance across different treatment groups over 97 days post-implantation. **E.** Cumulative incidence of tumor-related death of MM.1S-LucGFP-bearing mice across different treatments. The time origin was defined as the day of tumor implantation (day 0). Tumor-related death was defined as reaching a whole-body tumor radiance ≥ 1 x 10^10^ p/s/cm^2^/sr or meeting humane endpoint thresholds. Non-tumor deaths occurring prior to study endpoint (day 97) were accounted for as competing risks; surviving animals at day 97 were censored. Group comparisons for panels D and E were assessed using the statistical methods detailed in the Materials and Methods. *p*-values were adjusted using Hochberg method (ns, not significant; *, p < 0.05; **, p < 0.01; ***, p < 0.001).

In contrast, mice treceiving combined BCMA- and GPRC5D-BsTCE-encoding AAVs, or the dual-targeting BCMA/GPRC5D TriTE-expressing AAV, in addition to huPBMCs, showed pronounced antitumor efficacy. This was particularly evident in the BCMA/GPRC5D TriTE-treated group, in which all mice remained free of detectable tumor (radiance < 1 × 10 p/s/cm^2^/sr, equivalent to background levels) at the end of the study, 97 days post-tumor implantation (**Figures 3B and 3C**). To compare longitudinal tumor growth efficacy across treatment groups, tumor progression kinetics were analyzed using log2-transformed least-squares (LS) mean tumor radiance over the 97-day post-implantation period (**Figure 3D**). No statistically significant difference in tumor growth kinetics was observed between the eGFP control (green) and either of the single-targeting cohorts—BCMA BsTCE (blue) or GPRC5D BsTCE (red-orange). In contrast, simultaneously targeting both MM markers with either the combined BCMA + GPRC5D BsTCEs (purple) or the BCMA/GPRC5D TriTE significantly suppressed tumor burden compared to the eGFP control and single-targeting arms (*p* < 0.001). Notably, the BCMA/GPRC5D TriTE group controlled tumor progression significantly better than the two individual BsTCEs combined. This is consistent with our *in vitro* binding data (Figure 2), indicating that the stronger binding efficiency of the BCMA/GPRC5D TriTE to MM cells translates to superior *in vivo* antitumor activity. Importantly, we consistently observed graft-versus-host disease (GvHD) during the later stages of the study. Affected mice typically presented with low or undetectable tumor burdens, excessive hair loss, and severe weight drop that ultimately required them to be euthanized at a humane endpoint. This occurred more frequently in male recipients receiving multiple doses of huPBMCs. Dual-antigen targeting, via either the combined single vectors or the BCMA/GPRC5D TriTE, significantly reduced the cumulative incidence of tumor-related death compared to single-agent treatments (**Figure 3E**). This resulted in 6 out of 9 (combination) and 7 out of 9 (TriTE) animals surviving to the day 97 study endpoint. Complete event counts, competing non-tumor mortalities, and numbers at risk are detailed in **Supplementary Table 1.** Together, these data demonstrate that AAV-mediated TCE therapy can effectively target MM in vivo and that simultaneous targeting of two tumor antigens improves response durability and tumor-related survival.

### Dual-antigen targeting TriTE circumvents single-BsTCE extramedullary escape and exhibits prolonged in vivo durability

To investigate the mechanisms underlying treatment failure in the single-BsTCE groups from the study presented in Figure 3, we harvested bone marrow (BM), peripheral blood (PBL), and metastatic tumor nodules from animals at their designated study endpoints for immunophenotypic profiling by flow cytometry. Compared to the saline-only control group, where the mouse BM was heavily infiltrated with tumor cells, we could rarely detect tumor cells (using GFP as a surrogate marker) in the BM or PBL (not shown) of the remaining cohorts treated with huPBMCs plus AAV at their respective endpoints (**Figure 4A**, left panel). Instead, most treated mice reached their study endpoints due to the development of extramedullary disease (EMD), except for the specific individuals that developed the GvHD-like symptoms. These extramedullary tumors were predominantly found in the intraperitoneal cavity as solid masses, or around the neck and spine, where they extravasated from the bone structure, with very minimal infiltration of effector cells (CD4^+^ or CD8^+^ T cells) (**Figure 4A**, right panel). Importantly, BCMA and GPRC5D expression levels remained stable on the GFP^+^ MM.1S cells recovered from AAV-TCE-treated mice compared to saline or eGFP control animals (**Figure 4B**), suggesting that antigen escape was not the driving factor behind the EMD observed in the single BCMA- or GPRC5D-BsTCE treatment groups.

**Figure 4.**
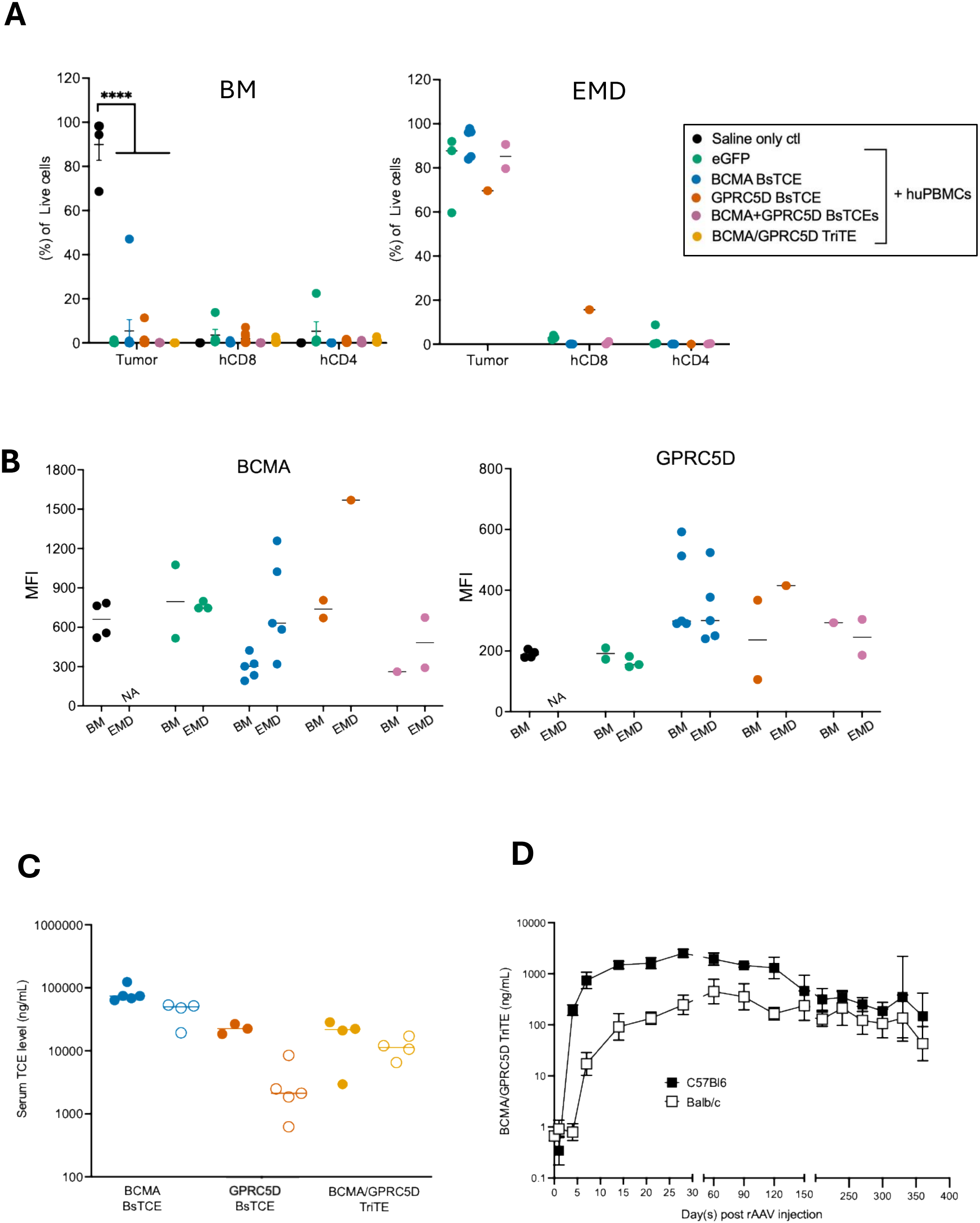
Dual-antigen targeting TriTE circumvents single-BsTCE extramedullary escape and exhibits prolonged in vivo durability. **A.** Flow cytometry analysis of AAV-TCE-treated, MM.1S-LucGFP-bearing mice from Figure 3 at study endpoint, showing the percentage of GFP-positive tumor cells as well as infiltrating CD4^+^ and CD8^+^ T cells in the bone marrow (BM) and extramedullary disease/tumor (EMD). Error bars represent the SEM. **B.** Flow cytometry analysis of BCMA (left) and GPRC5D (right) expression on GFP^+^ cells isolated from the bone marrow (BM) or extramedullary disease (EMD) of the experimental animals in Figure 3 at endpoint. NA, not applicable. MFI, mean fluorescence intensity. **C.** Serum levels of TCEs in the experimental animals from Figure 3 at the study endpoint. Closed and open circles represent male and female mice, respectively. Error bars represent the SEM. **D.** Longitudinal serum levels of TCEs in male C57BL/6 and BALB/c mice following a single administration of AAVrh74-BCMA/GPRC5D TriTE (5 x 10^12^ vg/kg) on day 0. Serum levels were monitored through day 360. At each indicated time point, samples were collected from a rotating subset of 3–5 mice from a total cohort of 15 animals. Day 0 samples were collected before AAV administration. Error bars represent SEM.

Furthermore, systemic serum TCE levels remained high across all AAV-TCE-treated cohorts at the study endpoint, maintaining average concentrations between 3000 and 80,000 ng/mL (**Figure 4C**). These data indicate that high concentrations of TCEs were able to sustain throughout the study, supporting the durable therapeutic potential of the AAV-BCMA/GPRC5D TriTE platform. To systematically evaluate AAV-BCMA/GPRC5D TriTE transgene stability and long-term expression kinetics, we intravenously administered the AAV vector to immunocompetent male C57BL/6 and BALB/c mice at a dose of 5 × 10¹² vg/kg (*n* = 15 per strain). To minimize physiological stress, a rotating subset of 3–5 mice was sampled longitudinally at designated intervals from baseline through day 360. Serum BCMA/GPRC5D TriTE levels across all longitudinal time points were evaluated simultaneously. Circulating BCMA/GPRC5D TriTE was detected as early as day 1 in C57BL/6 mice and day 4 in BALB/c mice. Serum expression peaked between days 28 and 60, reaching approximately 2,500 ng/mL in C57BL/6 mice and 500 ng/mL in BALB/c mice. Despite a subsequent gradual decline, robust expression persisted through day 360 at approximately 225 ng/mL and 50 ng/mL, respectively (**Figure 4D**), demonstrating long-term transgene persistence with limited terminal clearance over 360-day period.

### Single-dose AAV-BCMA/GPRC5D TriTE achieves durable complete responses against advanced dissemination but not localized subcutaneous disease

The marked antitumor efficacy of the AAV-BCMA/GPRC5D TriTE in the systemic model—characterized by complete tumor clearance and a lack of extramedullary disease (EMD)—prompted us to evaluate this treatment platform within a localized solid tumor model. Following an identical treatment regimen, with systemic AAV administration on day 4 and two sequential doses of 5 × 10 huPBMCs initiated on day 5 after subcutaneous (sub-q) MM.1S-LucGFP implantation, the AAV-BCMA/GPRC5D TriTE failed to provide a survival benefit compared to the eGFP control group. Subcutaneous tumors in both groups progressed rapidly, requiring only 7–10 days from becoming palpable to reach the predetermined study endpoint criteria (tumor volume ≥ 2,000 mm³ or tumor length ≥ 2 cm) (**Supplementary Figure 3**). This highlights the likely current structural limitations of systemic AAV-BCMA/GPRC5D TriTE therapy in either reaching this site of disease or in overcoming a solid tumor microenvironment.

Next, we examined the therapeutic threshold of this platform against high-burden disseminated tumor models. Because huPBMCs provide the effector T cells in our model, their administration marks the initiation of TCE-mediated cytotoxicity. Using the same experimental parameters outlined in Figure 3, we delayed the first huPBMC injection from day 5 to day 14 (**Figures 5A–5E**) or day 28 (**Figures 5F–5I**) to model increasing degrees of tumor dissemination. Although dual-antigen targeting with the combined, separate BCMA- and GPRC5D-BsTCE-encoding AAVs significantly delayed tumor-related death compared to the AAV-eGFP control cohort in the day-14 delayed treatment model (**Figure 5E**), all 10 mice in this combination group eventually succumbed to disease progression (**Figures 5B–5D**). In contrast, 7 out of 10 mice in the AAV-BCMA/GPRC5D TriTE group achieved a complete response (CR; radiance < 1 × 10 p/s/cm^2^/sr) through week 16, while only 2 mice in this group developed progressive disease (PD; radiance > 1 × 10 p/s/cm^2^/sr), demonstrating that BCMA/GPRC5D TriTE treatment effectively controlled tumor burden and significantly prolonged tumor-specific survival (**Figures 5B–5D and Supplementary Table 2**). Notably, the day-14 delayed huPBMC protocol resulted in less nonspecific allogeneic cytotoxicity against implanted tumors and delayed onset of GvHD-like symptoms, making the therapeutic benefits of the AAV-BCMA/GPRC5D TriTE treatment more apparent. However, when treatment was delayed until day 28, the pre-existing disease burden was substantially greater. All animals across all cohorts reached the study endpoint by week 6 (**Figures 5G and 5H**), including those in the AAV-BCMA/GPRC5D TriTE group, though this group still demonstrated significantly better tumor control than the eGFP-treated cohort (**Figure 5I**). Collectively, these results demonstrate that a single administration of dual-antigen-targeting AAV-BCMA/GPRC5D TriTE provides long-lasting therapeutic transgene expression that can effectively control advanced tumor burden and achieve durable CR in disseminated disease models.

**Figure 5.**
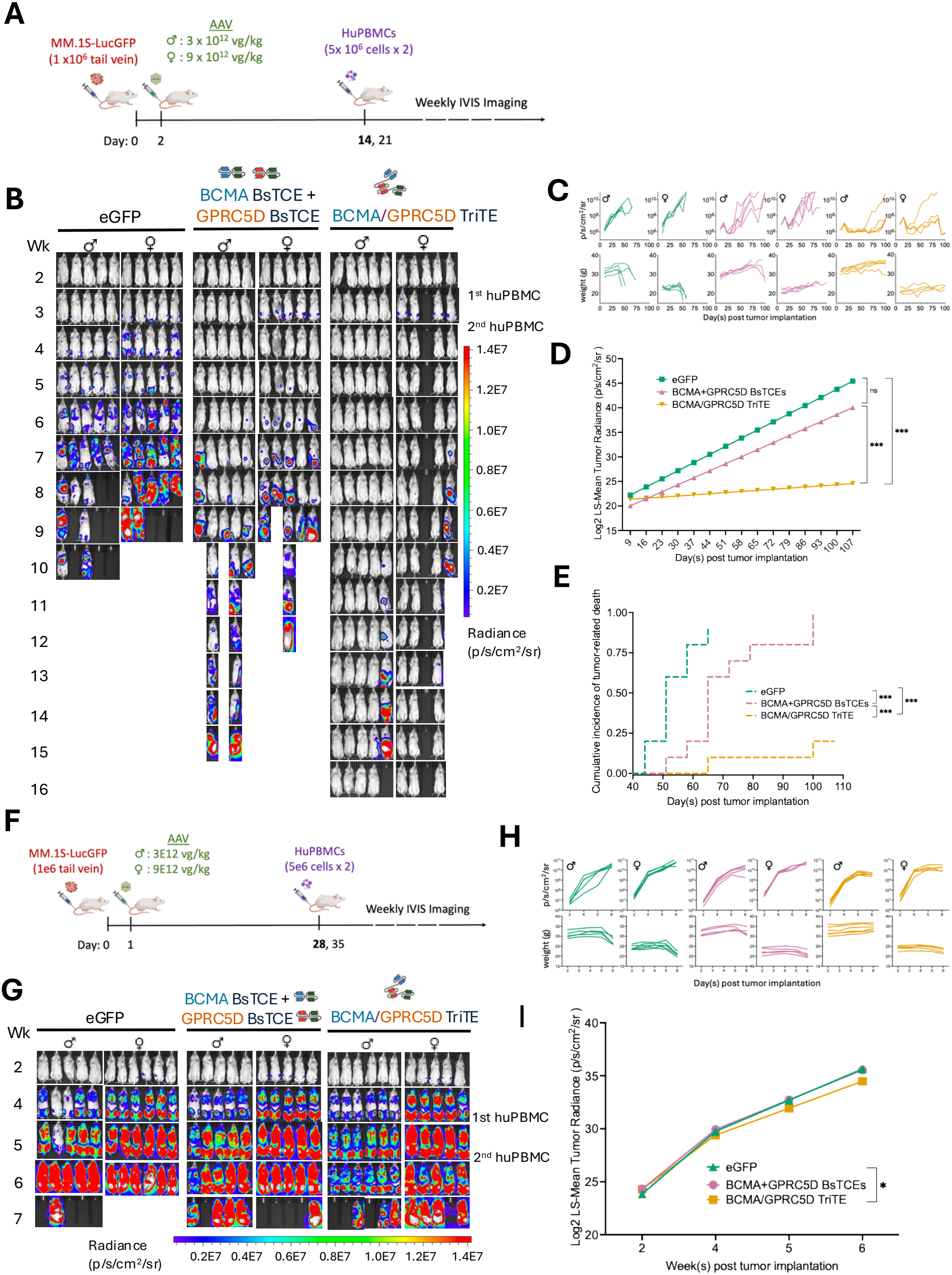
Single-dose AAV-BCMA/GPRC5D TriTE achieves durable complete responses against advanced dissemination. Evaluation of AAV-BCMA/GPRC5D TriTE therapy in various MM.1S-LucGFP-bearing tumor models. **A–E.** Two-week delayed huPBMC treatment model; **F–I.** Four-week delayed huPBMC treatment model. **A and F.** Experimental design scheme detailing cell implantation, AAV administration (eGFP control, BCMA+GPRC5D BsTCEs (2× total AAV load), or BCMA/GPRC5D TriTE), and the huPBMC administration timeline (*n* = 5 per sex per group). **B and G.** Longitudinal bioluminescent imaging of mice from each treatment group over time. **C and H.** Individual whole-body bioluminescent signals (p/s/cm^2^/sr) and body weights (g) over time. **D and I.** Longitudinal tumor progression represented as LS mean tumor radiance across treatment groups over entire study period. **E.** Cumulative incidence of tumor-related death across validation cohort. Day 107 as study endpoint. Competing risk analysis, endpoint definitions, censoring thresholds, and all group comparisons were performed as described in Figure 3E and the Materials and Methods. *p*-values were adjusted using Hochberg method (ns, not significant; *, p < 0.05; **, p < 0.01; ***, p < 0.001).

### Low doses of AAV-BCMA/GPRC5D TriTE effectively control multiple myeloma tumor burden in mice

To determine the minimum effective AAV dose and define the corresponding therapeutic serum levels of BCMA/GPRC5D TriTE, we administered varying doses of AAV-BCMA/GPRC5D TriTE to cohorts of NSG-SGM3 mice intravenously implanted with MM.1S-LucGFP cells. AAV vector was administered on day 3 at doses ranging from 1 × 10¹¹ to 3 × 10¹² vg/kg in male mice, and from 3 × 10¹¹ to 9 × 10¹² vg/kg in female mice. This was followed by two sequential injections of 5 × 10 huPBMCs on days 14 and 21, with disease progression monitored by weekly bioluminescence imaging (**Figure 6A**). Compared with the AAV-eGFP control groups, all cohorts treated with AAV-BCMA/GPRC5D TriTE exhibited robust antitumor activity beginning around weeks 3–5, corresponding to 1–2 weeks after the first huPBMC injection, regardless of dose or sex. However, by week 7, half or more of the mice in the AAV-eGFP control groups and the lowest-dose AAV-BCMA/GPRC5D TriTE groups of both sexes (male: 1 × 10¹¹ vg/kg; female: 3 × 10¹¹ vg/kg) showed progressive tumor growth, providing an early indication of treatment failure (**Figure 6B**). Although some animals in the higher-dose cohorts eventually developed PD, higher doses of AAV-BCMA/GPRC5D TriTE generally demonstrated durable tumor control. Based on longitudinal modeling of tumor progression kinetics using least-squares (LS) means compared against the eGFP control, the minimum effective dose was estimated to be approximately 3 × 10¹¹ vg/kg in male mice and 1 × 10¹² vg/kg in female mice (**Figure 6C**). The corresponding serum BCMA/GPRC5D TriTE levels measured from week 7 (d49) blood samples showed a clear dose-dependent relationship, ranging from approximately 0.1 to over 20,000 ng/mL (**Figure 6D**). Based on these efficacy results, the minimum effective therapeutic serum concentration of the BCMA/GPRC5D TriTE is estimated to be 1-10 ng/mL, although individual variability may contribute to treatment failure, as some mice with TriTE levels at or above this range still developed PD.

**Figure 6.**
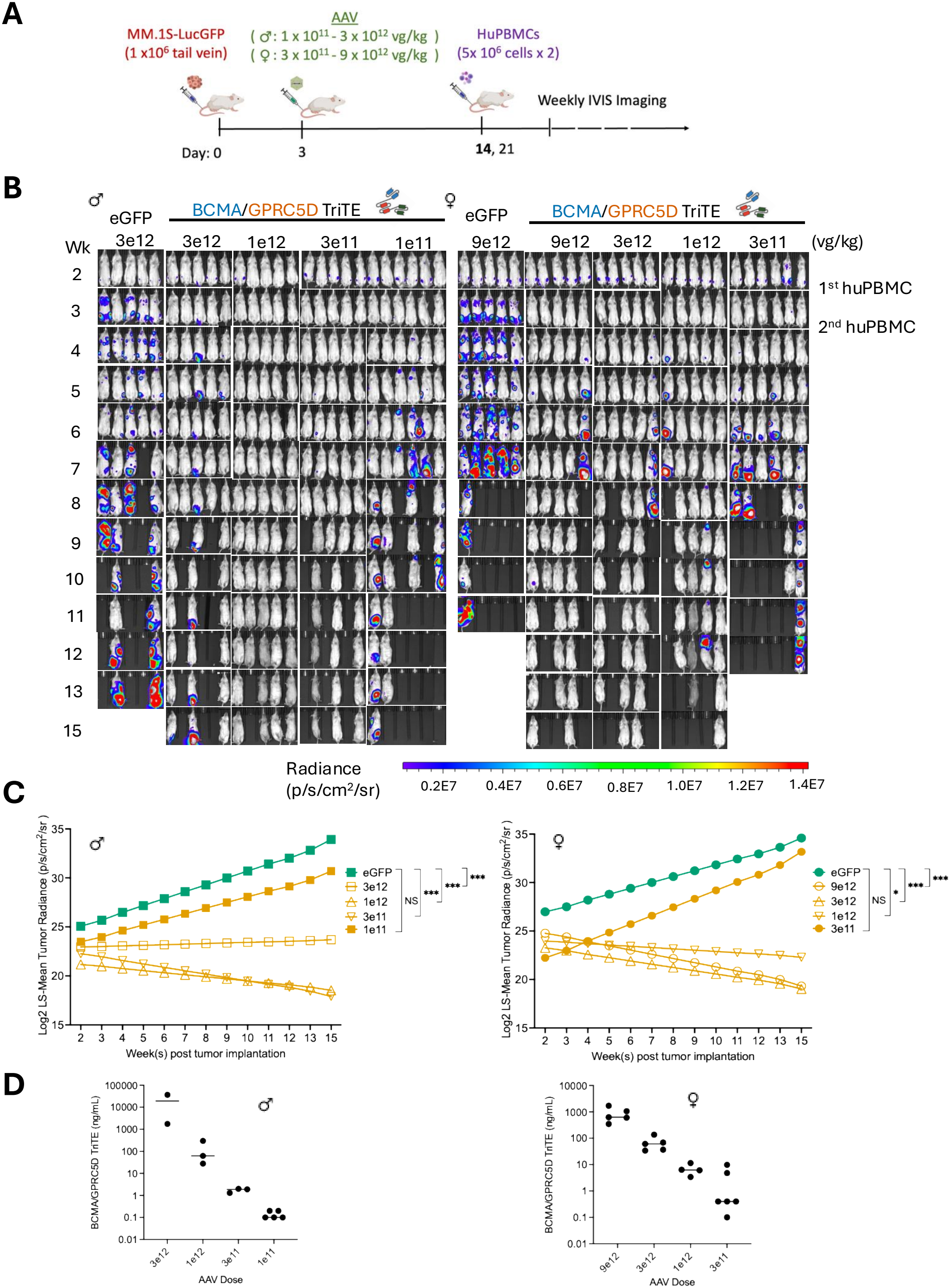
Dose de-escalation of AAV-BCMA/GPRC5D TriTE therapy against multiple myeloma. For all multi-graph panels, data from male cohorts are displayed on the left and female cohorts on the right. **A.** Experimental design scheme and timeline detailing cell implantation, AAV dose variations, and huPBMC administration workflows (n = 5-6 per sex per group; female cohorts received a 3-fold higher baseline equivalent dose than males across all levels). **B.** Longitudinal bioluminescent imaging of mice from each treatment group over time. **C.** Longitudinal tumor progression represented as LS mean tumor radiance across treatment groups over 15 weeks post-implantation. **D.** Serum levels of AAV-BCMA/GPRC5D TriTE at wk 7 in mice treated with different AAV doses. For panel **D**: Error bars represent the SEM. Statistical significance for group comparisons was assessed using the methods detailed in the Materials and Methods. *p*-values were adjusted using Hochberg method (ns, not significant; *, p < 0.05; **, p < 0.01; ***, p < 0.001).

## Discussion

We utilized an AAV-based platform to chonically express TCE for the treatment of MM. We showed that functional TCEs against MM, either single-targeting BCMA or GPRC5D BsTCEs or dual-targeting BCMA/GPRC5D TriTE, can be produced via transient viral plasmid transfection or AAV transduction. *In vitro*, we demonstrated that these viral vector-expressing TCEs are target-specific; *in vivo*, we demonstrated that antitumor efficacy is much better when targeting both BCMA and GPRC5D than when targeting only one antigen. The construct targeting both on the same molecule, BCMA/GPRC5D TriTE, demonstrated the greatest therapeutic efficacy. We detected high levels of BCMA/GPRC5D TriTE in the serum of those complete-responding NSG-SGM3 mice up to day 97 and for nearly a year in immunocompetent animals, indicating long-lasting expression of the therapeutic protein. Lastly, we showed that AAV-BCMA/GPRC5D TriTE treatment at approximately 3 × 10^11^ in male and 1 × 10^12^ vg/kg in female mice were able to sustain serum 1-10 ng/mL levels associated with therapeutic activity. Such gene therapy-based approaches offer the potential for an off-the-shelf, single-dose treatment that provides long-lasting TCE expression and could potentially be applied to a variety of tumor types beyond MM.

Although we generated two LucGFP dual-reporter MM cell lines, only MM.1S-LucGFP cells showed reliable tumor engraftment timelines in NSG-SGM3 mice. However, no tumor take was observed in mice implanted with RPMI8226-LucGFP cells via tail vein injection, and it took more than 3 months for palpable tumors to develop following subcutaneous implantation. We chose NSG-SGM3 mice for the PBMC-humanized tumor model in this study because they lack murine T, B, and NK cells while providing human cytokines (SCF, GM-CSF, and IL-3) to support human immune cell survival. We consistently observed faster tumor engraftment and greater tumor burden in female NSG-SGM3 mice than in male recipients engrafted with MM.1S-LucGFP cells. Because MM.1S cells were derived from a female patient, this phenomenon may be related to the cells growing better in the environment of female mice, which may provide a more supportive hormonal background than male mice. The lower tumor burden observed in male NSG-SGM3 mice was rapidly targeted and, in some cases, cleared by effector cells in the huPBMCs through allogeneic graft-versus-tumor (GvT) activity (in the AAV-eGFP control group) and TCE-directed T-cell killing when huPBMCs were administered on day 5, an early treatment time point. Consequently, activated effector T cells likely continued to proliferate in the human immune cell-supportive NSG-SGM3 environment even after the target tumors were largely eliminated. As a result, GvHD-like symptoms developed much earlier and with greater severity in male mice. The nonspecific tumor clearance mediated by GvT was not observed when huPBMCs were administered on day 14, when clear evidence of tumor engraftment was present (radiance >1 × 10^7^ p/s/cm^2^/sr), and the onset of GvHD-like symptoms was also delayed or reduced. In this study, we used the same lot of huPBMCs, isolated from a single donor, for all in vivo experiments. This donor lot showed the least GvT and GvHD-like activity compared with other lots during our screening process (data not shown). We also reduced the weekly dose of 5 × 10^6^ huPBMCs to two doses because, in our original experimental design, almost all mice receiving five doses developed GvHD-like symptoms within approximately 4–5 weeks. Other approaches, such as switching to NOD scid gamma major histocompatibility complex (MHC) class I/II double-knockout (NSG-DKO) mice as recipients, may be useful in future experiments to mitigate this issue.

Although BCMA- or GPRC5D-directed TCEs effectively mediated target-specific T-cell killing in vitro, targeting either antigen alone failed to control MM.1S-LucGFP tumor burden *in vivo*. Interestingly, we detected very few GFP^+^ MM.1S cells in the bone marrow of treatment-failure mice. Instead, these mice succumbed to tumor burden characterized by extensive extramedullary disease (EMD), with solid tumor masses frequently appearing in the peritoneal cavity and showing minimal T-cell infiltration. BCMA and GPRC5D expression remained detectable on these EMD lesions, with similar expression levels across different treatment groups, suggesting that antigen downregulation may not be the primary cause of treatment failure. Consistent with the current trend toward dual-targeting T-cell redirecting therapies, simultaneous targeting of BCMA and GPRC5D, particularly with the *cis*-expressing BCMA/GPRC5D TriTE, demonstrated the best treatment outcomes.

With the approval of T-cell-redirected therapies like Carvykti (22), Abecma (CAR-T) (3) and Tecvayli (4), Elrexfio (bispecific) (23), the outcomes of patients with MM have been greatly improved. To advance these therapies further and avoid treatment failure due to antigen escape or downregulation, efforts have focused on simultaneously targeting multiple MM-associated antigens. Currently, several clinical trials based on this concept are underway. Among the most advanced is ramantamig (JNJ-79635322), a BCMA × GPRC5D × CD3 trispecific antibody, which achieved a 100% overall response rate in a Phase 1 study among patients naïve to prior BCMA- and GPRC5D-directed therapies at the recommended Phase 2 dose (24) and has now advanced to Phase 3 studies. A recent study further demonstrated that ramantamig mediated superior cytotoxicity against 32 MM patients BM samples compared not only to single-targeted bispecific antibodies, but also to the their combintaions, while remaining less affected by the presence of soluble BCMA (25). Consistent with these findings, our results demonstrate that combing OR-gate dual-antigen coverage (26) within a single TriTE yields more durable *in vivo* tumor control than either mono BsTCE alone or the two co-administered together.

In summary, we have demonstrated that a single administration of AAV-BCMA/GPRC5D TriTE can provide sustained, long-term expression of a therapeutic protein that effectively targets and controls disseminated multiple myeloma. Our work provides a strong mechanistic rationale for the future clinical evaluation of long-lasting, off-the-shelf, AAV-mediated TCE expression for patients with relapsed or refractory multiple myeloma.

## Acknowledgements

This work is supported by a sponsored research agreement with Vironexis Biotherapeutics.

## Author Contributions

PYW conceived and designed the study. PYW, CYC, and BJH developed the methodology, conducted the investigations, performed data analyses, and interpreted the results. XM performed the statistical analyses of the in vivo studies. PYW and TPC drafted the manuscript. AMG, MC, AR, SV, BK, and TPC contributed to resources, technical support, and project administration. All authors reviewed and approved the final manuscript for submission.

## Competing Interests

PYW, TPC, SV, and BK are co-inventors on a pending patent related to this work. PYW, CYC, BH, MAC, AR, SV, BK, and TPC hold equity in Vironexis Biotherapeutics, Inc., who holds an exclusive license from Nationwide Children’s Hospital for this technology. AR, SV, and BK are employed by Vironexis. This work was supported by a sponsored research agreement to TPC and Nationwide Children’s Hospital from Vironexis. The remaining authors (XM, AMG) have nothing to declare.

## Data Availability Statement

All data supporting the findings of this study are included in the manuscript and its Supplementary Information files. Additional raw data generated during the current study are available from the corresponding author upon reasonable request.

