## Supplementary Information for "Single-Dose AAV Gene Therapy With a Dual-Targeting BCMA/GPRC5D T-Cell Engager Outperforms Monospecific Engagers in Multiple Myeloma Mouse Xenografts"

**Supplementary Tables**

- Supplementary Table 1. Animal endpoints and event counts for Figure 3E ..…………..11
- Supplementary Table 2. Animal endpoints and event counts for Figure 5E ..…………. 12

**Supplementary Methods**

**Cell Culture**

All cell lines were maintained in their recommended media formulations supplemented with 10% fetal bovine serum (FBS), 100 U/mL penicillin, and 100 μg/mL streptomycin. The All cell lines were maintained in incubators at 37°C with 5% CO₂.

**Plasmid Construction**

Peptide sequences for single-chain variable fragments (scFvs) against human BCMA/TNFRSF17 were derived from idecabtagene vicleucel (for #1004idec), teclistamab (for #1519Tecl), pavurutamab (#1524Pavu), and J22.9-xi (#1527J22.9-xi). The peptide sequence for the anti-GPRC5D scFv was constructed from SEQ ID NO: 109, disclosed in U.S. Patent No. 10,590,196. All T-cell engagers (TCEs) in this study contain the same anti-CD3ε scFv (clone L2K-07 from blinatumomab).

***In vitro* T cell killing assays**

T-cell killing was assessed using the CellTiter 96® AQueous Non-Radioactive Cell Proliferation/MTS Assay (Promega, Madison, WI, USA) according to the manufacturer's protocol. Briefly, adherent target cells (A673-BCMA or A673-GPRC5D; 1 × 10⁴/well) were co-cultured with huPBMCs in transparent flat-bottom 96-well plates at an E/T ratio of 10 in the presence of HEK293T conditioned media containing TCEs from plasmid transfection or AAV transduction. Samples were run in triplicate. At the endpoint, wells were washed twice with saline buffer, resuspended in 100 µL media, and incubated with 20 µL MTS/PMS reagent at 37°C for 2–4 h. Absorbance was measured at 490 nm using a Synergy 2 plate reader (BioTek, Winooski, VT, USA). Cell viability was calculated relative to the control HEK293T conditioned media group (293T ctl). For MM cell lines, T-cell killing was monitored under the same co-culture conditions using an IncuCyte 2023A Analysis System (Sartorius, Göttingen, Germany) at 37°C and 5% CO₂. Phase-contrast and/or fluorescent images were automatically acquired at two micro-positions per well every 1–2 h for 7 days. Image sequences were compiled using IncuCyte SX5 software to generate time-lapse movies for evaluating killing kinetics. Representative images from days 3–7 were selected for qualitative presentation.

**Purification of BCMA , GPRC5D BsTCEs and BCMA/GPRC5D TriTE proteins**

Purified BCMA-, GPRC5D- BsTCEs and BCMA/GPRC5D TriTE proteins were synthesized by GeneArt (a subsidiary of Thermo Fisher Scientific, Regensburg, Germany). In short, codon-optimized DNA sequences were appended with a 6-His tag (absent in the rAAV-produced TCEs), packaged into proprietary plasmid vectors, and used to transfect Expi293F cells. Conditioned medium from these transfected cells was collected 3 to 4 days later and run through HisTrap purification columns. Protein purity was confirmed via Coomassie stain, Western blot, and analytical size-exclusion chromatography. Protein concentrations were determined by measuring absorbance at 280 nm using a NanoDrop device and the calculated E1% extinction coefficient. Aliquots of purified protein were stored at -80°C.

**TCE Binding Characterization Assays**

Binding of TCEs to tumor antigens was evaluated by cell-based ELISA, whereas CD3ε binding was assessed by flow cytometry-based competition assay. For ELISA, MM.1S cells (1 × 10⁴/well) were seeded in 96-well plates, blocked with 1% bovine serum albumin (BSA; BioWorld, Dublin, OH, USA) for 30 min at room temperature (RT), and incubated with His-tag-purified TCEs for 1–2 h at RT with shaking (Thermolyne; Thermo Fisher Scientific). After washing with 1% BSA, cells were incubated with HRP-conjugated anti-His antibody (clone J099B12; BioLegend) for 30–60 min at RT with shaking. Following another wash, tetramethylbenzidine (TMB; Thermo Fisher Scientific) was added for color development according to the manufacturer's instructions. The reaction was stopped with 1 M H₂SO₄, and absorbance was measured at 450 nm using a Synergy 2 plate reader (BioTek). For the CD3ε competition assay, Jurkat cells (1 × 10⁵/sample) were blocked with 5% human Fc receptor blocker (Miltenyi Biotec) in FACS buffer (PBS containing 1% FBS and 1 mM EDTA) for 30 min on ice, followed by incubation with purified TCEs for 1–2 h on ice. Cells were washed and stained with FITC-conjugated anti-human CD3ε antibody (clone OKT3; BioLegend) for 30 min on ice. After washing, cells were fixed with 1% paraformaldehyde (Electron Microscopy Sciences, Hatfield, PA, USA) for 5 min on ice, and fixation was quenched with excess FACS buffer. Pacific Blue-conjugated anti-human CD45 antibody (clone HI30; BioLegend) was included as a negative control. Samples were acquired using a BD LSRFortessa flow cytometer (BD Biosciences). MFI was determined using FlowJo v10 (BD Biosciences), and graphs were generated using GraphPad Prism v10.6.0 (GraphPad Software, Boston, MA, USA).

**Antibody Staining and Flow Cytometry**

To evaluate in vitro target cell lines, cells were harvested, washed with PBS, and resuspended in native culture media. For in vivo samples, single-cell suspensions from BM, blood, and EMD were utilized. All samples were centrifuged at 300 × *g*, resuspended in FACS buffer (1% FBS and 1 mM EDTA in PBS), and blocked for 15 min using either 10% human Fc blocking reagent (Miltenyi Biotec, Auburn, CA, USA) for human cell lines or a mixture of 5% mouse Fc block (clone 2.4G2; BD Biosciences) and 5% human Fc block for murine tissue samples. Blocked cells were stained for 30 min at 4°C. Target cell lines were stained with Brilliant Violet 421™-conjugated anti-human CD269 (BCMA) antibody (clone 19F2; Cat #357520; BioLegend, San Diego, CA, USA) and Alexa Fluor® 647-conjugated anti-human GPRC5D antibody (clone 571932; Cat #FAB63001R; R&D Systems, Minneapolis, MN, USA). Mouse tissue samples were stained with PE-anti-human/murine CD11b (clone M1/70), PerCP-anti-human CD45 (clone 2D1), PE-Cy7-anti-human CD8 (clone SK1), APC-Cy7-anti-human CD4 (clone SK3), and Brilliant Violet 421™-anti-human BCMA (all from BioLegend), alongside Alexa Fluor® 647-anti-human GPRC5D (R&D Systems). Following incubation, all samples were washed with FACS buffer, fixed in 1% paraformaldehyde on ice for 5 min, and acquired on a BD LSRFortessa X-20 cell analyzer (BD Biosciences). Data were analyzed using FlowJo software, version 10.0.3 (BD Biosciences).

***In vivo* bioluminescent imaging**

Tumor progression was monitored using a Xenogen IVIS Spectrum and analyzed with Living Image 4.8.2 software (Revvity, Inc., Hopkinton, MA). Mouse imaging was initiated 1–2 weeks after tumor cell injection and then conducted weekly thereafter until the experimental endpoint. Each mouse received an intraperitoneal injection of 100 μL (3 mg) of XenoLight Rediject D-Luciferin (PerkinElmer, Waltham, MA) and was maintained under isoflurane gas anesthesia for 10 min prior to imaging. Identical regions of interest (ROIs) were manually drawn over the whole body of each mouse. **Tumor burden was quantified as whole-body tumor radiance, expressed in units of photons per second per square centimeter per steradian (p/s/cm²/sr),** based on an auto-exposed image as determined by the system software. **Progressive disease and humane endpoint thresholds were defined as a tumor radiance** ≥ 1 x 10^8^ and 1 x 10^10^ **p/s/cm²/sr, respectively.** Additional sets of images were captured at 60-second exposures for display purposes in the figures.

**Tissue Dissociation and Single-Cell Isolation**

For immune composition analysis in in vivo efficacy studies, bone marrow (BM), peripheral blood, and extramedullary solid tumor masses (EMD) were harvested from mice at the study endpoint. BM was harvested from both the tibiae and femurs of each mouse. The bones were flushed through a 23-gauge needle several times, and the eluate was filtered through a 35-µm cell strainer tube (Falcon; Corning Life Sciences, Corning, NY, USA). Red blood cells (RBCs) were removed using Ammonium-Chloride-Potassium (ACK) lysing buffer (Gibco; Thermo Fisher Scientific, Grand Island, NY, USA). For blood analysis, approximately 100 µL of whole blood was collected via submandibular venipuncture into EDTA tubes (BD Biosciences, San Jose, CA, USA). Blood samples were mixed with 250 µL of 2% dextran (Sigma-Aldrich, St. Louis, MO, USA) and incubated at 37°C for 30 min to sediment erythrocytes. The leukocyte-rich supernatant was transferred and centrifuged at 400 × *g*, and residual RBCs were lysed using ACK buffer. EMD samples were mechanically minced and digested in PBS containing 150 µg/mL DNase I and 25 µg/mL Liberase (both from Roche Diagnostics, Indianapolis, IN, USA) at 37°C for 1 h. Digested tissues were passed through 70-µm cell strainers (Fisher Scientific, Waltham, MA, USA), and single-cell suspensions were isolated by centrifugation and treated with ACK lysing buffer at room temperature for 5 min to yield single-cell suspensions.

**Pharmacokinetic analysis of Serum TCE level**

Submandibular blood was collected in Microtainer blood collection serum separator tubes with clot activator gel (Becton, Dickinson Co, Franklin Lakes, NJ, USA) and allowed to clot for 30 min. These tubes were then centrifuged at 10,000 x *g* for 5 min at room temperature and the serum supernatants were transferred to new tubes and stored at -80 °C. Serum TCE levels were determined using the T Cell Activation Bioassay (Promega, Madison, WI) in accordance with the manufacturer’s listed protocol. Briefly, mouse sera were diluted in RPMI 1640 medium, and 25 μL of these samples were plated in white opaque 96-well plates with 25 μL of MM.1S target cells and 25 μL of Jurkat NFAT-Luc reporter effector cells (an E/T ratio of 2). Serial dilutions of known concentrations of purified BCMA BsTCE, GPRC5D BsTCE, or BCMA/GPRC5D TriTE proteins were used to make standard curves. After 6 hours of coculture at 37°C, 50 μl of Bio-Glo Luciferase Assay reagent (Cat# G7940, Promega) was added to each well and total luminescence was recorded on a Synergy 2 plate reader (BioTek) using an integration time of 1 second. Data were analyzed using GraphPad Prism 10.6.0 (GraphPad Software) to construct four-parameter logistic curves and interpolate concentrations in unknown serum samples against their respective standards.

**Supplementary Figure 1**

**Supplementary Figure 1. MTS assay for *in vitro* T-cell killing via BCMA, GPRC5D BsTCEs or BCMA/GPRC5D TriTEs on A673 cells expressing myeloma-associated antigens.**

A673 target cells expressing BCMA (A673-BCMA, left) or GPRC5D (A673-GPRC5D, right) were treated with HEK293T supernatants containing different clones of BCMA BsTCEs, GPRC5D BsTCE, or BCMA/GPRC5D TriTEs. The targets were then co-cultured with human PBMCs (huPBMCs, effectors) at E:T ratio of 10. Three days post-coculture, non-attached cells (floating effectors and dead cells) were washed off, and an MTS/PMS assay was performed on the remaining adherent cells. Data are representative of multiple independent experiments showing similar trends. N = 3, and error bars represent SD.

A673-GPRC5D

A673-BCMA

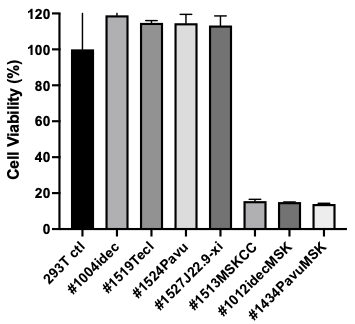

BCMA BsTCEs

GPRC5D BsTCE

TriTEs

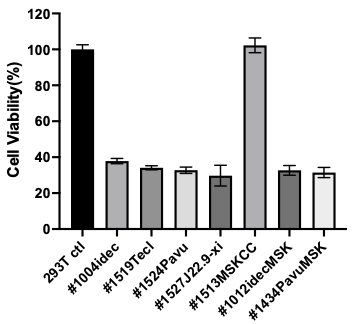

BCMA BsTCEs

GPRC5D BsTCE

TriTEs

**Supplementary Figure 2**

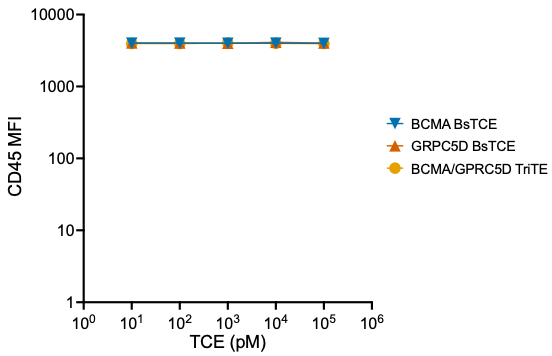

**Supplementary Figure 2. BCMA BsTCE, GPRC5D BsTCE, and BCMA/GPRC5D TriTE do not compete with anti-CD45 binding on Jurkat cells.**

Various concentrations of purified His-tagged MM TCEs were incubated with Jurkat cells for 2 hours, followed by staining with anti-CD45 antibodies. Flow cytometry analysis was then performed to evaluate potential competition between MM TCEs and the anti-CD45 antibody for cell-surface binding.

Jurkat

**Supplementary Figure 3**

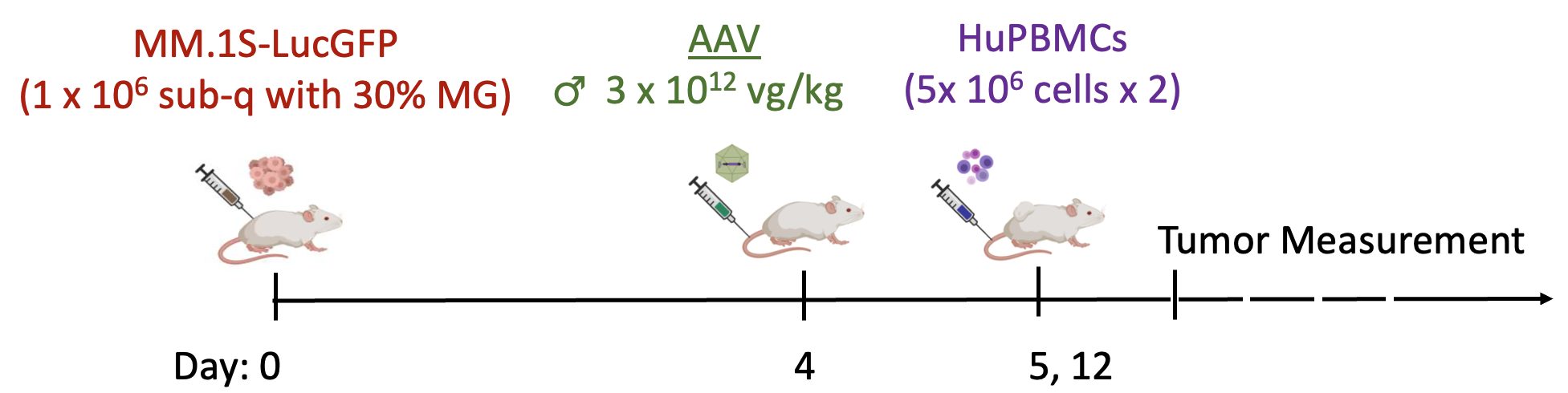

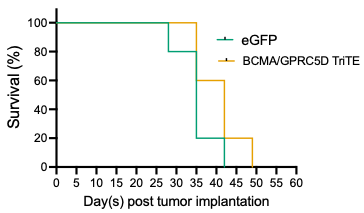

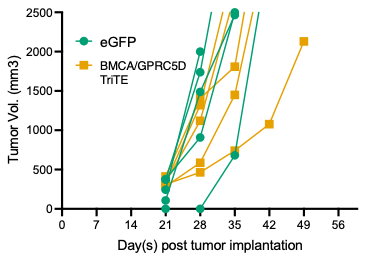

**A**

**Supplementary Figure 3. AAV BCMA/GPRC5D TriTE therapy showed limited antitumor efficacy in a subcutaneous solid tumor model.**

A. Experimental design scheme and timeline illustrating tumor cell implantation, AAV administration, and huPBMC treatment. MM.1S-LucGFP cells (1 x 10^6^) suspended in 30% Matrigel (MG) were subcutaneously implanted into 10 male NSG-SGM3 mice on day 0. AAV was administered on day 4 at a dose of 3 x10^12^ vg/kg per mouse (N = 5 per group), followed by huPBMC administration on days 5 and 12. Tumor size was measured weekly using calipers. B. Tumor volume was determined by: V = (L x W^2^) π/6, where *L* is the tumor length and *W* is the tumor width. Humane endpoints were defined as tumor volume ≥ 2,000 mm³, tumor length ≥ 2 cm, body weight loss > 20%, or the appearance of morbidity. C. Kaplan–Meier survival curves were plotted.

huPBMCs x 2

huPBMCs x 2

**B**

**C**

**Supplementary Table 1**

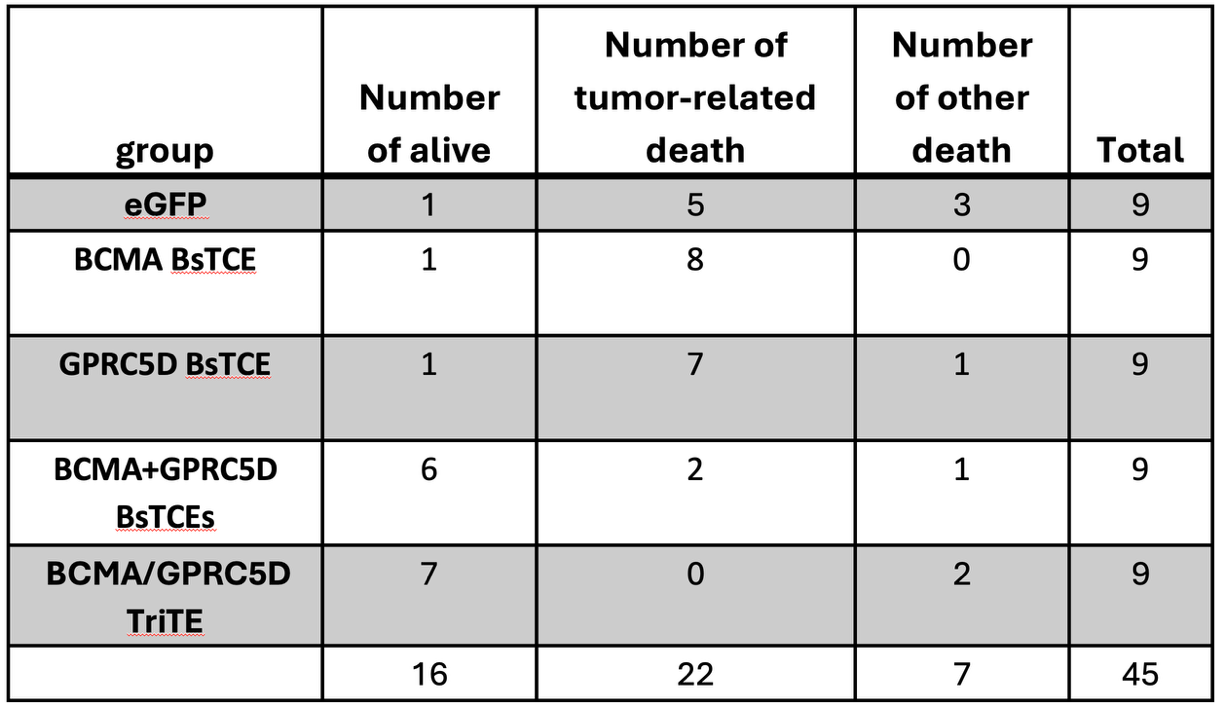

**Supplementary Table 1. Summary of animal endpoints and event counts at day 97 post-implantation for Figure 3E.**

Data indicate the specific numbers of surviving animals censored at the study endpoint (day 97), tumor-related deaths, and non-tumor deaths across all treatment groups (total enrolled *n=*45, *n*=9 per group). Tumor-related death was defined as reaching a whole-body tumor radiance threshold of ≥ 1 × 10¹⁰ p/s/cm²/sr or exhibiting severe tumor-associated morbidity requiring humane euthanasia. Non-tumor deaths were primarily attributed to model-associated xenogeneic Graft-versus-Host Disease (xeno-GvHD) clinical manifestations common to the huPBMC-engrafted NSG-SGM3 system. These non-tumor deaths occurred prior to day 97 and were statistically accounted for as competing risks using Gray's test.

**Supplementary Table 2**

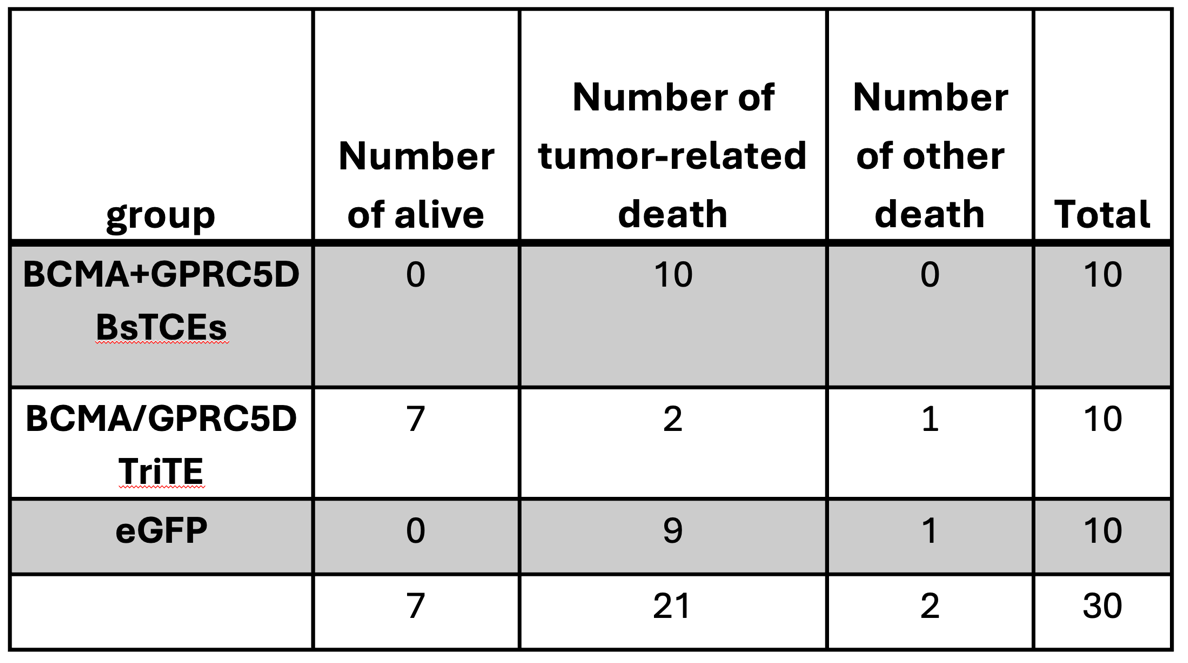

**Supplementary Table 2. Summary of animal endpoints and event counts at day 107 post-implantation for Figure 5E.**

Data indicate the specific numbers of surviving animals censored at the study endpoint (day 107), tumor-related deaths, and non-tumor deaths across validation cohort (total enrolled *n* = 30; *n* = 10 per group). Tumor-related death was defined as reaching a whole-body tumor radiance threshold of ≥ 1 × 10¹⁰ p/s/cm²/sr or exhibiting severe tumor-associated morbidity requiring humane euthanasia. Non-tumor deaths occurring prior to day 107 were statistically accounted for as competing risks using Gray's test. Note: The bottom summary row counts reflect a grand total of 2 non-tumor deaths and 30 total animals across the three experimental groups.
